# Life stage and local site shape the epigenetic signature of ocean acidification in vent limpets

**DOI:** 10.64898/2026.12.10.772802

**Authors:** Silvia G. Signorini, Joana L. Santos, Marco R. Giulio, Marco Munari, Fabio Crocetta, Michela D’Alessandro, Maria Cristina Gambi, Camilla Della Torre, Alexandra A.-T. Weber

**Affiliations:** Department of Aquatic Ecology, Swiss Federal Institute of Aquatic Science and Technology (Eawag), Ueberlandstrasse 133, 8600 Dübendorf, Switzerland; Department of Biosciences, University of Milan, Via Celoria 26, 20133 Milan, Italy; Department of Integrative Marine Ecology, Stazione Zoologica Anton Dohrn, Villa Comunale, 80121 Naples, Italy; Department of Biology, Stazione Idrobiologica Umberto d’Ancona, University of Padova, Isola San Domenico, 30015 Chioggia (Venice), Italy; NBFC, National Biodiversity Future Center, Piazza Marina 61, 90133 Palermo, Italy; National Institute of Oceanography and Applied Geophysics – OGS, Borgo Grotta Gigante, 42/c, Sgonico, 34014 Trieste, Italy

**Keywords:** acclimatization, DNA methylation, environmental epigenetics, natural pH gradient, *Patella*, phenotypic plasticity

## Abstract

Volcanic CO₂ vents are natural laboratories for ocean acidification, where populations live at low pH throughout life. DNA methylation is a candidate mechanism of acclimatization, yet field studies rarely test whether vent–control differences exceed those between ambient pH sites. We addressed this with a replicated design of two vent systems, two limpet species and two life stages. We characterised genome-wide DNA methylation in 147 *Patella caerulea* and *Patella ulyssiponensis* along the Castello Aragonese pH gradient (Ischia; pH 8.1 to <7.4), and in *P. caerulea* at San Giorgio (Sicily; pH 8.1 and 7.8), with two ambient sites per Ischia dataset as a baseline. In *P. caerulea* adults, methylation divergence increased with the pH contrast, from 4.4% of tested regions between ambient sites to 9.4% at the most acidified site. Juveniles showed no gradient, suggesting that the pH signal builds up during life at the vent. In *P. caerulea* juveniles and *P. ulyssiponensis*, differences between ambient sites were as large as those between ambient and acidified sites. Correcting for this baseline removed about half of the functional categories that a single control would have attributed to acidification. A small set of the remaining categories, including development, cell differentiation, cell cycle, cell motility, transcription and carbohydrate metabolism, recurred in both species, consistent with the larger size and energy reserves of vent limpets. Overall, the strength of methylome divergence at low pH depended on species, life stage, and site, whereas the functions involved were repeatable once site effects were removed.

## Introduction

Ocean acidification is one of the best-documented consequences of rising atmospheric CO_2_. Surface ocean pH has already fallen by about 0.1 units and is projected to reach about 7.7 by 2100 under high emissions (Ma et al., 2023), with calcifying organisms among those most affected (Leung et al., 2022; Alter et al., 2024). Most of what we know about biological responses comes from laboratory exposures lasting days to months (Leung et al., 2022; Missionário et al., 2026), which cannot show how populations respond after a lifetime, or several generations, at low pH. Volcanic CO_2_ vents provide this missing dimension. Around vents such as the Castello Aragonese at Ischia, CO_2_ emitted from the seafloor creates stable pH gradients over tens of metres, along which communities lose diversity, biomass, and most calcifiers (Hall-Spencer et al., 2008; Kroeker et al., 2011, 2013; Foo et al., 2018; Teixidó et al., 2018; Gambi et al., 2025). The few species that persist at the lowest pH are natural models of tolerance to future ocean conditions (Calosi et al., 2013; Gambi et al., 2016).

How these species persist is less clear. Tolerance can arise from phenotypic plasticity, from genetic adaptation or from both, and the two are difficult to separate in natural populations (Missionário et al., 2026). DNA methylation lies at the interface between them. Environmentally induced changes in methylation are a form of plasticity and may allow rapid acclimatization, while methylation can also be partly heritable and genetically determined, so that epigenetic and genetic population structure are often coupled (Silliman et al., 2023; Venney et al., 2023; Bogan & Yi, 2024). In invertebrates, methylation is concentrated in gene bodies, where it is associated with stable expression and lower transcriptional noise (Dixon & Matz, 2022; Venkataraman et al., 2024; Johnson & Wong, 2026).

Low pH alters DNA methylation in pteropods, oysters, corals, and copepods under laboratory conditions (Putnam et al., 2016; Liew et al., 2018; Bogan et al., 2020; Downey-Wall et al., 2020; Chandra Rajan et al., 2021; Lim et al., 2021; Lee et al., 2022; Venkataraman et al., 2022, 2024). Field evidence is scarce, and it points to a strong influence of local conditions: oysters outplanted to two mariculture sites developed methylation profiles that depended on the site (Dang et al., 2023). This raises a specific problem for vent studies. Vent and control sites differ in more than carbonate chemistry, and most studies compare vent populations with a single control site. Without an estimate of how much methylation differs between sites that share ambient pH, a difference between vent and control cannot be attributed to acidification, and the lack of such baselines is considered a major obstacle for environmental epigenetics in the field (David et al., 2026).

A second open question is when a pH signal appears in the methylome. Many marine invertebrates disperse as planktonic larvae, so that juveniles that have recently settled at a vent may originate from populations elsewhere, whereas adults have lived at the site for years. If methylation differences accumulate with exposure, or if selection after settlement favours particular methylation states, divergence between vent and control populations should increase with age. Comparing life stages at the same sites can therefore show whether the methylome records the time spent at low pH, yet such comparisons are rare in natural populations.

Limpets of the genus *Patella* are among the few calcifiers that persist at the most acidified sites of Mediterranean vents (Hall-Spencer et al., 2008; Rodolfo-Metalpa et al., 2011; Aliende et al., 2023; D’Alessandro et al., 2024). They are keystone grazers of rocky shores (Burgos-Rubio et al., 2015; Vafidis et al., 2020), and their lecithotrophic larvae spend one to several weeks in the plankton (Ferranti et al., 2018, 2021), so that populations a few kilometres apart are likely to be connected by dispersal. At the Castello Aragonese, individuals of *P. caerulea* from acidified sites are larger and store more glycogen than limpets from ambient sites, and they upregulate carnitine and fatty acid metabolism, indicating that they compensate for an energetic cost of living at low pH (Signorini et al., 2025a, 2025b). However, whether these differences involve epigenetic changes is unknown.

Here we used a replicated field design to test whether limpets carry a pH-specific signal in their methylome, and when in life it appears. We characterised genome-wide DNA methylation in two species (*P. caerulea* and *P. ulyssiponensis*) along the steep pH gradient of the Castello Aragonese (Ischia; pH 8.1 to < 7.4), and in adults and juveniles of *P. caerulea* at Ischia and at a second, milder vent at San Giorgio (Sicily; pH 7.8). Each Ischia dataset included two ambient sites, providing a baseline of methylation divergence in the absence of acidification. If DNA methylation contributes to acclimatization to low pH, we expected methylation divergence between ambient and acidified sites to (i) exceed divergence between the two ambient sites, (ii) increase with the pH contrast, (iii) be greater in adults than in juveniles if it builds up with exposure, and (iv) involve similar functions in both species and both vent systems.

## Materials and Methods

### Study sites

The study included two CO_2_ vent systems in the Tyrrhenian Sea (Figure 1A). The Castello Aragonese vent at Ischia (40°43′53.83″N, 13°57′53.75″E) has a natural pH gradient along which three sites are defined: N1 with ambient pH (∼8.1), N2 with intermediate pH (∼7.7), representative of conditions expected by 2100, and N3 with pH below 7.4 (Foo et al., 2018; Teixidó et al., 2018, 2024). Gas emissions consist mostly of CO_2_ (90.1–95.3%), with N_2_ (3.2–6.6%), O_2_ (0.6–0.8%), Ar (0.08–0.1%) and CH_4_ (0.2–0.8%), and no sulphur compounds (Calosi et al., 2013; Foo et al., 2018; Gambi et al., 2020, 2025; Signorini et al., 2025a). Mean pH was 8.00 ± 0.08, 7.78 ± 0.18 and 7.24 ± 0.33 at the three sites, respectively (Foo et al., 2018). The San Giorgio vent (38°10′55.0″N, 14°56′03.6″E), in the Gulf of Patti (Sicily), belongs to the Aeolian–Tindari–Letojanni fault system and was first characterised in 2021 (D’Alessandro et al., 2024). Its gas emissions are mostly CO_2_ (98.1%), with N_2_ (1.02%), CH_4_ (0.43%), O_2_ (0.14%) and traces of He, H_2_ and CO, and seawater pH in the study area ranged between 8.04 and 7.84, with no significant differences in temperature and salinity (D’Alessandro et al., 2024).

**Figure 1:**
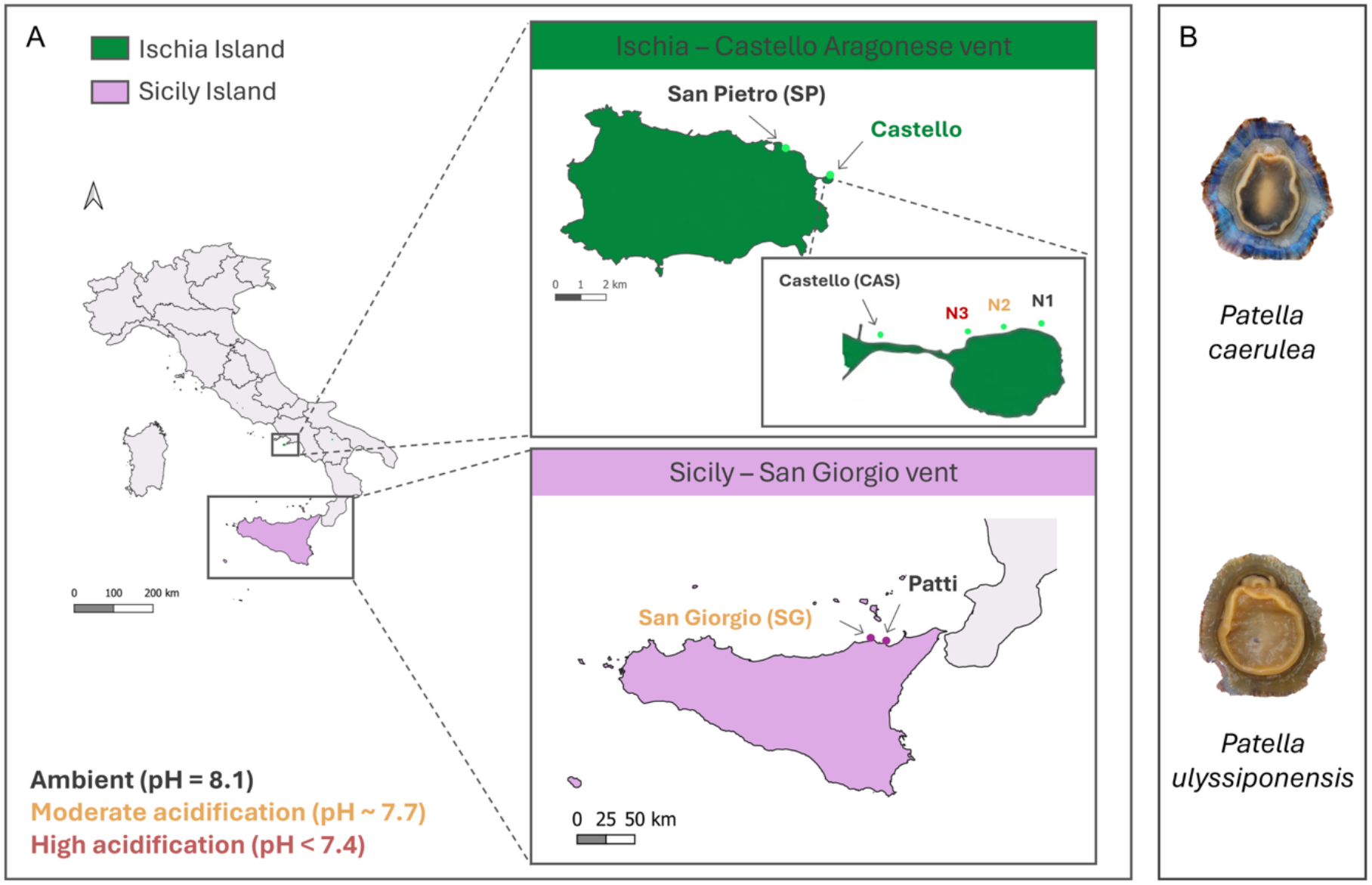
Sampling sites and illustrative pictures of the focal species. (A) Location of the Castello Aragonese vent (Ischia) and the San Giorgio vent (Sicily). Maps were made with QGIS 3.44.0. (B) Specimens of *Patella caerulea* and *Patella ulyssiponensis* collected at the vent systems.

### Sample collection

Adults (shell length > 1.5 cm) and juveniles (shell length < 1.5 cm) of *Patella* species were collected by snorkeling at 1–2 m depth in 2023 and 2024, detaching them from the rocks with a knife (Figure 1B; Table 1). At Ischia, limpets were collected at the three sites of the northern pH gradient of the Castello Aragonese vent (N1: pH ∼8.1; N2: pH ∼7.7; N3: pH < 7.4) and at an external ambient site. San Pietro (40°44′47.6″N, 13°56′40.42″E; pH 8.1), about 4 km from the vent, has been used as external control in several previous studies (Calosi et al., 2013; Migliaccio et al., 2019; Munari et al., 2022; Aliende et al., 2023; Signorini et al., 2023, 2025a, 2025b; Simonetti et al., 2025). Because a promenade was being built along the San Pietro shore in 2024, juveniles were instead collected at Castello control (CAS) (40°43′55.4″N, 13°57′38.7″E; pH 8.1), along the bridge that connects the Castello Aragonese to the mainland. Both external sites have temperature, salinity, light, depth, and hydrodynamic conditions similar to the vent area. Each Ischia dataset therefore included two ambient sites (N1 and San Pietro or Castello control). At San Giorgio, adults and juveniles of *Patella* species were collected at an acidified site (pH 7.8) and at Marina di Patti (pH 8.1), about 3.5 km from the vent (Table 1). Samples were preserved in absolute ethanol and stored until processed. Details of all individuals are given in Table S1.

**Table 1.** Sampling sites, pH, sampling dates, life stages and sample sizes of *P. caerulea* and *P. ulyssiponensis*. Collected = individuals processed; retained = individuals passing the enzymatic conversion and species-identity filters described below.

| **Species** | **Vent system** | **Site (abbreviation)** | **pH** | **Sampling date** | **Life stage** | **Collected** | **Retained** |
|---|---|---|---|---|---|---|---|
| *P. caerulea* | Sicily | Marina di Patti (Patti) | 8.1 | 03/09/2024 | adults | 8 | 7 |
|  |  |  |  | 03/09/2024 | juveniles | 12 | 10 |
|  |  | San Giorgio (SG) | 7.8 | 03/09/2024 | adults | 8 | 6 |
|  |  |  |  | 03/09/2024 | juveniles | 8 | 6 |
|  | Ischia | San Pietro (SP) | 8.1 | 01/02/2023, 31/08/2023 | adults | 15 | 12 |
|  |  | Castello control (CAS) | 8.1 | 27/08/2024 | juveniles | 13 | 9 |
|  |  | N1 | 8.1 | 31/08/2022, 01/02/2023 | adults | 15 | 12 |
|  |  |  |  | 27/08/2024 | juveniles | 14 | 4 |
|  |  | N2 | 7.7 | 31/08/2022, 01/02/2023 | adults | 15 | 14 |
|  |  |  |  | 27/08/2024 | juveniles | 14 | 10 |
|  |  | N3 | < 7.4 | 31/08/2022, 01/02/2023 | adults | 15 | 14 |
|  |  |  |  | 27/08/2024 | juveniles | 15 | 9 |
|  | **Total** |  |  |  |  | **152** | **113** |
| *P. ulyssiponensis* | Ischia | San Pietro (SP) | 8.1 | 01/02/2023 | adults | 8 | 8 |
|  |  | N1 | 8.1 | 01/02/2023 | adults + juveniles | 9 + 3 | 11 |
|  |  | N2 | 7.7 | 01/02/2023 | adults + juveniles | 8 + 1 | 9 |
|  |  | N3 | < 7.4 | 01/02/2023 | adults + juveniles | 3 + 3 | 6 |
|  | **Total** |  |  |  |  | **35** | **34** |

### DNA extraction and library preparation

Genomic DNA was extracted from the internal part of the foot tissue with the E.Z.N.A. Tissue DNA Kit (Omega Bio-tek), following the manufacturer’s instructions. Foot tissue was chosen to avoid contamination with DNA from gut contents and other organisms in the viscera. One sample (N2_feb_5) was extracted from visceral tissue owing to a dissection error. DNA was quantified with a Qubit 4.0 fluorometer (High Sensitivity dsDNA Assay; Invitrogen), its integrity was checked on 1.6% agarose gels (≈100 ng DNA, 110 V for 90 min), and purity was assessed with a NanoDrop Eight spectrophotometer. Samples with A260/280 < 1.7 or A260/230 < 2.0 were extracted again (Versmessen et al., 2024) (Table S2). Methylated (CpG-methylated pUC19) and unmethylated (lambda phage) control DNA was added to each sample before library preparation to estimate conversion efficiency.

For each sample, 300 ng of DNA in low-EDTA TE buffer were sheared to 240–290 bp with a Q800R2 sonicator (Qsonica). Shearing time was adjusted to DNA integrity: 5–25 min for high-molecular-weight DNA, 2 min for partly degraded DNA, and no shearing for highly degraded DNA (Table S2). Individual libraries were prepared with the NEBNext Enzymatic Methyl-seq Kit (New England Biolabs, v6.0_3/20), which converts unmethylated cytosines to uracils enzymatically and protects 5-methylcytosine and 5-hydroxymethylcytosine. We chose enzymatic conversion over bisulfite treatment because it causes less DNA fragmentation and yields higher-quality libraries (Hoppers et al., 2020; Simons et al., 2025). Libraries were prepared with half volumes of DNA input and reagents, a protocol we previously validated (Daniels et al., 2024). The protocol consists of ligation of EM-seq adaptors to end-repaired and dA-tailed DNA, oxidation of 5mC and 5hmC by TET2, denaturation with formamide, deamination of unmethylated cytosines by APOBEC, and PCR amplification. Library size was checked on a TapeStation 4150 (D1000 ScreenTape; Agilent Technologies) and concentration measured with the Qubit Broad Range dsDNA Assay (Table S2). Libraries were combined into two equimolar pools (100 fmol each) and sequenced on an Illumina NovaSeq 6000 (150 bp paired-end) at the Functional Genomics Center Zurich, targeting a mean depth of 12× per individual. *Patella caerulea* adults and juveniles from Ischia were sequenced in different runs, whereas adults and juveniles from Sicily, and adults and juveniles of *P. ulyssiponensis*, were sequenced together.

### Data processing, quality control and molecular species identification

Data were processed on the Euler high-performance computing cluster (ETH Zürich). Read quality was assessed with FastQC v0.12.1 (Andrews, 2010) and MultiQC v1.30 (Ewels et al., 2016). Reads were aligned with BISCUIT v1.6.1 (biscuit index, biscuit align) (Zhou et al., 2024). *Patella caerulea* reads were aligned to the PatCaer1 assembly (GCA_036850965.1), which is near chromosome-scale, with 98% of the sequence in the 18 largest contigs (Halstead-Nussloch et al., 2024). This assembly was generated from an individual collected at San Pietro, and we preferred it to the more recent chromosome-level assembly (GCA_964341155.2) because a reference from the study population reduces reference bias (Thorburn et al., 2023). *Patella ulyssiponensis* reads were aligned to the reference genome GCA_963678685.1 (Mieszkowska et al., 2025).

All reads were also aligned to the pUC19 and lambda genomes to estimate conversion efficiency. Samples with < 97% methylation in pUC19 or > 5% methylation in lambda were excluded (Patel et al., 2024), which removed 15 *P. caerulea* samples; the retained samples had a mean methylation of 97.63% in pUC19 and 1.20% in lambda. Duplicates were marked with dupsifter v1.3.0 (Morrison et al., 2023), and BAM files were sorted and indexed with SAMtools v1.22.1 (Li et al., 2009). Mapping statistics were obtained with biscuit qc and samtools flagstat. Libraries yielded on average 69.9 million read pairs per individual (range 15 – 379 million) for *P. caerulea* and 45 million read pairs (range 18 – 188 million) for *P. ulyssiponensis*, of which respectively 99.5% and 99.8% mapped to their respective reference genome (Table S3). Quality-control statistics resulted in the exclusion of one *P. ulyssiponensis* sample from N1 site, due to extremely high proportion of methylated CG sites (> 95%) (Table S3). Because *Patella* species are difficult to distinguish morphologically, correct identification was assessed through the evaluation of mapping efficiency and with neighbour-joining trees built from mitochondrial variants using VCFtools v0.1.17 and the R packages ape, vcfR and poppr (Danecek et al., 2011; Kamvar et al., 2014; Knaus & Grünwald, 2017; Paradis & Schliep, 2019) (Figures S1, S2). Based on these results, 24 individuals, 19 of them juveniles and most from the Castello Aragonese, formed a separate clade and also had low mapping rates; they were removed (Figure S1). In particular, 11 of the 24 individuals (5 adults and 6 juveniles) were reassigned to *P. ulyssiponensis*, after the alignment to its reference genome and after the subsequent evaluation of mapping rates. All *P. ulyssiponensis* individuals clustered together (Figure S2). The final dataset comprised 113 specimens that were assigned to *P. caerulea* and 34 to *P. ulyssiponensis* (Table 1; Table S1). Owing to the small number of juveniles, *P. ulyssiponensis* adults and juveniles were analysed together.

Methylation was called with BISCUIT pileup (minimum mapping quality 20, minimum base quality 15), producing a merged VCF file that was compressed and indexed with biscuit bgzip and biscuit tabix. The VCF was filtered for genotype quality (--minGQ 20) and depth (--minDP 2) with VCFtools v0.1.17 and converted to BED format with biscuit vcf2bed, retaining CpG sites (-t cg) with coverage of at least 2 (-k 2). Methylation on the two strands of each CpG was merged with biscuit mergecg. Mean realised coverage was 6.92× (range 2.27–34.38×) for *P. caerulea* and 5.03× (range 2.57–20.71×) for *P ulyssiponensis*.

Although BISCUIT can infer genotypes jointly with methylation, genotype calls from enzymatically converted reads require higher and more uniform depth than methylation estimates: each heterozygous site must be resolved in each individual, conversion reduces the information available at C/T positions, and *P. caerulea* is highly heterozygous (Halstead-Nussloch et al., 2024). In exploratory analyses, genotype calls from our data were biased by sequencing depth, which differed between sequencing runs, and we therefore did not use them.

Differential methylation is less sensitive to depth in our design, because each test combined reads across all CpGs of a 1-kb window and across all individuals of a group, and because we compared the proportion of testable windows among comparisons.

Downstream analyses and figures were produced in R v 4.5.1 (R Core Team, 2025) with dplyr, ggplot2, reshape2, tidyverse, readr, data.table and ggrepel (Wickham, 2007, 2016; Wickham et al., 2019, 2022, 2024; Wiley & Wiley, 2020; Slowikowski et al., 2024).

### Differentially methylated regions

CpG data were analysed with methylKit v1.24.0 (Akalin et al., 2012; Huber et al., 2015). Sites with coverage below 3× or above the 99.9th percentile of each sample were removed to reduce PCR bias and increase statistical power. Sites were retained when covered in at least 70% of the individuals of each group (unite function). Global methylation structure was explored with principal component analysis (Figure S3). Differentially methylated regions (DMRs) were identified in non-overlapping 1-kb windows by logistic regression, using a *q*-value ≤ 0.01 and a mean methylation difference > 10%. Hereafter, tested windows are all 1-kb windows tested in a comparison, and DMRs are those meeting both thresholds. Windows on the mitochondrial genome were excluded from all counts and downstream analysis. No DMR overlap with the mitogenome (Table S4).

Pairwise comparisons were run separately for *P. caerulea* adults and juveniles. For the external ambient site at Ischia, San Pietro (adults) and Castello control (juveniles) were treated as the same level, because juveniles could not be collected at San Pietro in 2024. *Patella ulyssiponensis* comparisons were run on all individuals. Because the number of windows that could be tested depended on coverage within each pair of groups, we report DMRs as the proportion of tested windows that were differentially methylated. Overlaps of DMRs among the comparisons of each dataset were visualized with UpSet plots in UpSetR v.1.4.1 (Conway et al. 2017) (Fig. 2).

**Figure 2:**
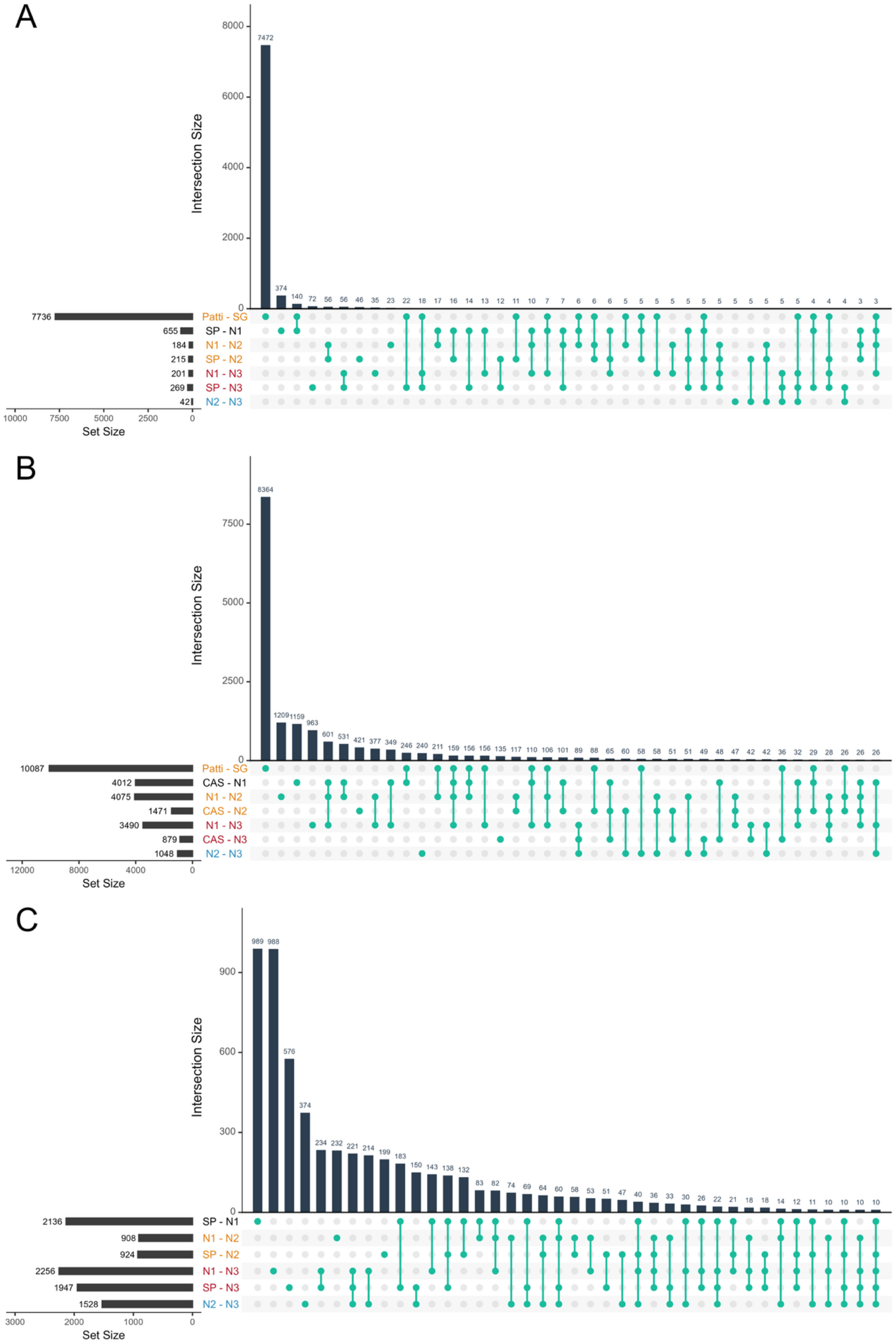
Overlap of differentially methylated regions (DMRs) (q ≤ 0.01, mean methylation difference > 10%) among pairwise comparisons in (A) *P. caerulea* adults, (B) *P. caerulea* juveniles and (C) *P. ulyssiponensis*. Horizontal bars show the number of DMRs per comparison (as in Table S4); vertical bars show the number of DMRs found in exactly the combination of comparisons indicated by the connected dots and in no other comparison; the 40 largest combinations are shown. Comparison names are coloured by acidification class, as in Figure 3.

### Gene Ontology annotation and enrichment

Protein sequences were obtained from the *de novo* annotation of *P. caerulea* (Halstead-Nussloch et al., 2024) and from the Ensembl annotation of *P. ulyssiponensis* (GCA_963678685.1). Functional annotation was performed with InterProScan v5.78-109.0 (Jones et al. 2014), and Gene Ontology (GO) terms (Ashburner et al., 2000; Gene Ontology Consortium, 2023) were mapped to protein-coding genes represented by mRNA features in the GFF3 annotations. At least one GO term was assigned to 14,687 of 23,938 *P. caerulea* genes (61.4%; 5,331 distinct terms) and to 14,019 of 21,105 *P. ulyssiponensis* genes (66.4%; 5,379 distinct terms).

A gene was associated with a window whenever any part of its gene body overlapped that window. When several windows overlapped with the same gene, the gene was represented by the window with the largest absolute methylation difference. GO enrichment analyses were performed separately for each pairwise comparison. Genes associated with significant DMRs formed the focal set, and all genes with at least one GO term overlapping windows tested in that comparison formed the background. We did not use a common background because the set of testable windows depended on sequence coverage within each sample group and therefore differed substantially among comparisons. Only DMRs overlapping at least one gene with a GO term could enter the enrichment analysis, and their numbers are reported in Table S4.

Over-representation analysis was conducted with topGO (Alexa & Rahnenführer, 2024) with *weight01* algorithm and Fisher’s exact test. Analyses were performed separately for Biological Process, Molecular Function and Cellular Component ontologies, using a minimum node size of five annotated background genes (*nodeSize = 5)*. *P*-values were adjusted within each comparison and ontology with the Benjamini–Hochberg false discovery rate (FDR) procedure (Benjamini & Hochberg, 1995). The main analyses included all genes overlapping significant DMRs regardless of the direction of methylation change.

To compare species, life stages and vent systems, enriched GO terms were mapped to GO-slim categories, assigning each term to its most specific GO-slim ancestor, resolved through the GO graph using GO.db and AnnotationDbi (Carlson, 2024; Pagès et al., 2024). GO identifiers from all species and analyses were pooled first to obtain a common set of GO-slim mappings. Because few terms remained significant after correction for multiple testing, subsequent comparisons among datasets used terms with unadjusted Fisher’s exact test *p* < 0.05.

Pairwise comparisons were grouped into four classes according to the pH difference between sites: (i) ambient versus ambient, (ii) ambient versus moderate acidification, (iii) ambient versus high acidification and (iv) between two acidified sites. This grouping allowed enrichment patterns to be compared across species, life stages and vent systems. Each Ischia dataset included an ambient-versus-ambient comparison (two sites at pH ≈ 8.1), which we used as a baseline of methylation divergence in the absence of acidification. GO-slim categories enriched in an acidified comparison were retained only if they were not also enriched in the ambient versus ambient comparison of the same dataset. For the Sicily vent system, an equivalent ambient control comparison was not available, and thus, correction was performed using the Ischia baseline of the same species and life stage. Uncorrected results are provided in the Supplementary Material to allow evaluation of the effect of this assumption. All enrichment analyses were run in R v.4.4.0 (R Core Team, 2024) using topGO v.2.58.0, GO.db v.3.20.0, AnnotationDbi v.1.68, GenomicRanges v.1.58 (Lawrence et al., 2013), rtracklayer v.1.66.0 (Lawrence et al., 2009) and the tidyverse (Wickham et al., 2019), and figures were produced with ggplot2 v.4.0.4 (Wickham, 2016), ggh4x v.0.3.1 (van den Brand, 2024) and cowplot v.1.2.0 (Wilke, 2024).

### Use of generative artificial intelligence

Claude Opus 5.5 (Anthropic) was used for R and bash script development and optimization, and for improvement of the English language. The authors carefully reviewed all content and take full responsibility for the content of the publication.

## Results

### Global DNA methylation levels

Overall, 22.75% sites were methylated in *P. caerulea* and 23.70% in *P. ulyssiponensis*. Genome-wide methylation did not separate *P. caerulea* individuals by site, vent system, or life stage along the first two principal components (PC1 32.1%, PC2 14.4%; Figure S3A). Differentially methylated regions (DMRs) were found in all 20 pairwise comparisons (Figure 2A-C; Figure S4). Because coverage, and therefore the number of testable 1-kb windows, varied widely among comparisons (789–212,206 in *P. caerulea* adults, 16,060-268,998 in juveniles and 7,129-18,029 in *P. ulyssiponensis*; Table S4), we compare the proportion of tested windows that were differentially methylated. Most DMRs differed by 10–30% in mean methylation, and differences above 50% were rare (Figure S4). Between 12.5% and 27.2% of DMRs in *P. caerulea*, and between 40.2% and 53.8% in *P. ulyssiponensis* overlapped at least one gene with a GO term and could enter the enrichment analysis (Table S4). In every comparison, the proportion of differentially methylated windows was higher among windows overlapping genes than across all tested windows (Table S4).

### Most differentially methylated regions (DMRs) were specific to a single comparison

Most DMRs were unique to a single comparison: 93.7% in adult *P. caerulea*, 72.2% in juveniles, and 57.4% in *P. ulyssiponensis* (Figure 2A-C). DMRs between Marina di Patti and San Giorgio were largely absent from the Ischia comparisons (96.6% in adults and 82.9% in juveniles), partly because many more windows were tested in Sicily (Table S4). At Ischia, no site was associated with notably more shared DMRs in adults, with only 7-17 DMRs shared among all three comparisons involving a site (Figure 2A). In juveniles, N1, the group represented by only four individuals, showed the highest number of such DMRs, with 903 compared with 118-165 at the other sites (Figure 2B). In *P. ulyssiponensis*, N3 showed a similar pattern, with 290 shared DMRs versus 88-188 at the other sites (Figure 2C). DMRs distinguishing N3 from both ambient sites were predominantly hypomethylated at N3 in *P. caerulea* (68 of 108 in adults and 194 of 335 in juveniles) but predominantly hypermethylated in *P. ulyssiponensis* (455 of 647; Figures S5, S6).

### Methylation divergence increases with the pH contrast in adults but not in juveniles

In *P. caerulea* adults from Ischia, methylation divergence scaled with the pH difference between sites (Figure 3A). The two ambient sites, San Pietro and N1, differed at about 4.4% of tested windows, comparisons between ambient sites and N2 at about 7.7%, and comparisons with N3 at 8.3% (N1–N3) and 9.4% (SP–N3). The two acidified sites, N2 and N3, differed at 5.3%. Relative to San Pietro, DMRs were mainly hypomethylated at N1 (66%) and N3 (65%) but balanced at N2 (50%), while relative to N1 they were balanced at N3 (49% hypomethylated) and mainly hypermethylated at N2 (62%). Juveniles from the same sites showed no gradient. All Ischia comparisons gave similar proportions of DMRs (4.5–6.4%), including the comparison between the two ambient sites, Castello control (CAS) and N1 (5.9%), and hypermethylated and hypomethylated regions were balanced (43-63% hypomethylated). Adults showed a higher proportion of DMRs than juveniles in the three comparisons between the same Ischia sites (N1–N2: 7.7% versus 6.0%; N1–N3: 8.3% versus 6.4%; N2–N3: 5.3% versus 5.1%), whereas raw counts suggested the opposite, because adult comparisons had fewer tested windows. Between the two ambient sites the order was reversed (San Pietro–N1, 4.4%; Castello control–N1, 5.9%). At Sicily, where both life stages were collected on the same day and sequenced together, adults and juveniles diverged to the same extent (3.6% and 3.7% of tested windows, from 212,206 and 268,998 windows).

**Figure 3:**
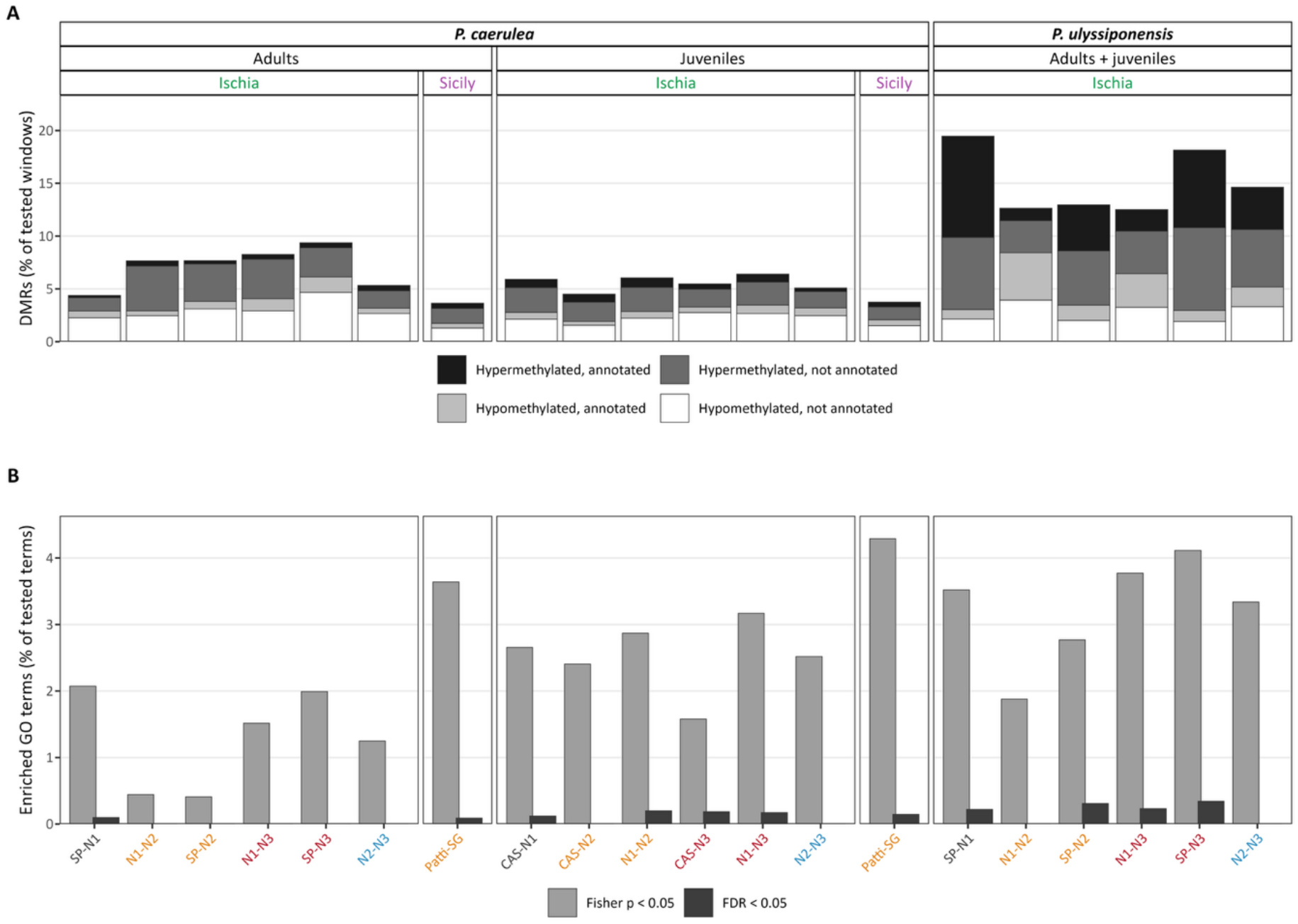
Differential methylation and functional enrichment in each pairwise comparison. (A) Differentially methylated regions (DMRs) as a percentage of tested 1-kb windows, split into hypermethylated (black and dark grey) and hypomethylated (light grey and white) DMRs (methylation at the second site relative to the first); the darker shade of each pair marks DMRs overlapping at least one gene with a GO term, which could enter the enrichment analysis. (B) Proportion of tested GO terms enriched at Fisher’s p < 0.05 (light grey) and at FDR <0.05 (dark grey). Panels are arranged by species, life stage and vent system (Ischia in green and Sicily in purple). P. ulyssiponensis adults and juveniles were analysed together. Label colours indicate the pH class of each comparison: ambient vs ambient (dark grey), ambient vs moderate acidification (orange), ambient vs high acidification (red) and between acidified sites (blue). SP, San Pietro; CAS, Castello control; N1-N3, Castello Aragonese gradient sites (pH 8.1, 7.7 and 7.4); Patti, Marina di Patti; SG, San Giorgio.

### In P. ulyssiponensis, the external ambient site was the most divergent

*Patella ulyssiponensis* showed the highest proportions of DMRs (12.5–19.5% of tested regions), and the two highest values involved San Pietro: 19.5% against N1 and 18.1% against N3 (Figure 3A). The direction of change depended on the reference site. Relative to San Pietro, 73.4–84.4% of DMRs were hypermethylated, including in the comparison with the other ambient site, whereas relative to N1 they were mainly hypomethylated at N2 (67%) and balanced at N3 (51%). In the PCA, a group composed mainly of juveniles from N1, N2 and N3 separated from the other individuals along PC1 (Figure S3B).

### Functional enrichment does not exceed the ambient baseline

Acidified comparisons showed no more functional enrichment than comparisons between ambient sites (Figure 3B). Only DMRs overlapping at least one gene with a GO term (Fig. 3A) could contribute to this analysis. On average, 2.8% of tested GO terms were enriched in ambient-versus-ambient comparisons (range 2.1–3.5%), 2.3% in ambient versus moderate acidification (0.41–4.29%), 2.69% in ambient versus high acidification (1.52–4.11%) and 2.37% between acidified sites (1.25–3.34%). Enrichment was lowest in *P. caerulea* adults at Ischia (0.41–2.07%), where gene universes were small (a maximum of 1,733 genes for San Pietro–N1, against a range of 1,956–6,739 genes in juvenile comparisons at Ischia, Table S4). Thirty-three terms passed a false-discovery rate of 0.05, at most 0.34% of tested terms per comparison (Table S5). Most were broad terms (ATP binding, cytoplasm, RNA binding, protein serine/threonine kinase activity) that were also significant between ambient sites. The only significant Biological Process term was protein ubiquitination, in the *P. ulyssiponensis* comparison between N1 and N3.

### A small set of functions recurs across species after baseline correction

Removing GO-slim categories that were also enriched in the ambient comparison of the same dataset substantially reduced the number of categories in each acidified comparison (Figure 4A; Figure S7A). At Ischia, 108 of the 213 categories enriched in acidified comparisons (51%) were also enriched between the two ambient sites of the same dataset. In *P. caerulea* adults from Ischia, at most two categories were enriched per comparison before correction (none for San Pietro-N2), and three of these five were shared with the baseline. In juveniles, 5–19 categories per comparison remained after correction, and in *P. ulyssiponensis* 3–15. The retained categories included tissue development and cell differentiation; vesicle-mediated transport, endosomal processes and endoplasmic reticulum functions; cell motility and cytoskeletal organisation; protein maturation and catabolism; and transmembrane transport and lipid binding (Figure 4B; Figure S7B). In the Ischia datasets, 27 Biological Process categories were retained, eight of which were shared by the two species: cell motility (retained in five comparisons), anatomical structure development, cell differentiation, mitotic cell cycle, mRNA metabolic process, DNA-templated transcription, carbohydrate metabolic process and protein catabolic process. Signalling was enriched in several acidified comparisons before correction, but it was also enriched between ambient sites in every dataset and was therefore removed (Figures S8, S9). Lipid metabolic process was removed in *P. caerulea* juveniles but retained in *P. caerulea* adults at Sicily and in the *P. ulyssiponensis* comparison between N2 and N3.

**Figure 4:**
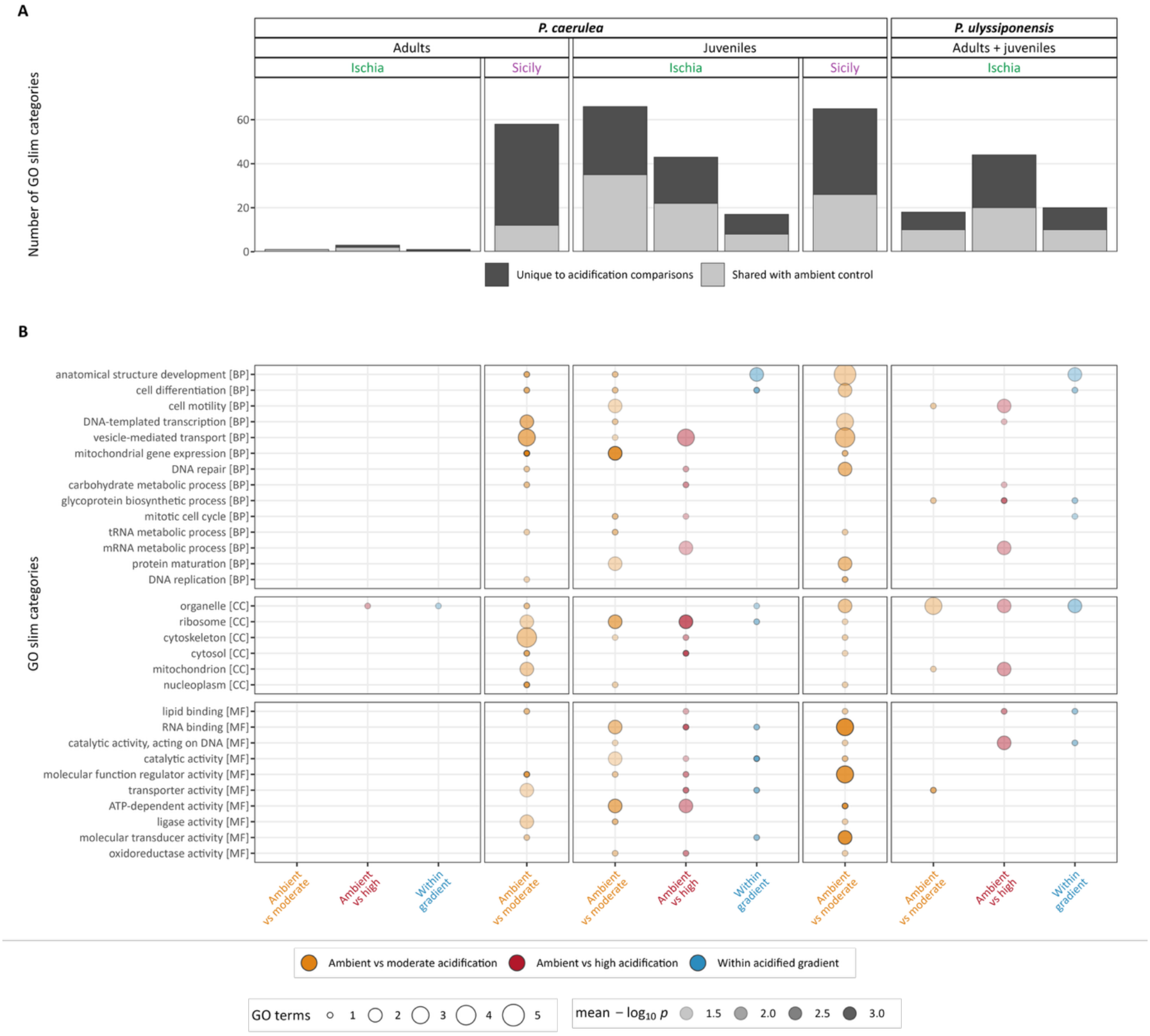
GO-slim categories enriched in acidified comparisons, grouped by pH class. (A) Number of GO-slim categories enriched in each acidification class, summed across the comparison in that class, and unique to acidified comparisons (dark grey) or also enriched in the ambient-versus-ambient comparison of the same dataset (light grey). (B) GO-slim categories retained after removing those shared with the ambient baseline. Circle colour indicates the acidification class; circle size, the number of contributing GO terms, summed across comparisons in the class; and colour saturation, the mean −log₁₀ unadjusted Fisher p of those terms, averaged across all supporting terms and weighted by term count. The 30 categories supported by the most comparisons are shown, grouped by ontology (BP, biological process; CC, cellular component; MF, molecular function). Baselines were San Pietro–N1 for *P. caerulea* adults and *P. ulyssiponensis*, and Castello control–N1 for *P. caerulea* juveniles. Sicily comparisons were corrected with the Ischia baseline of the same species and life stage.

## Discussion

Limpets living at volcanic CO_2_ vents carry a pH-associated signal in their methylome, but only as adults, and only once differences among ordinary sites are taken into account. Our replicated design allowed us to test the four expectations set out above. Divergence exceeded the ambient baseline and increased with the pH contrast in *P. caerulea* adults, but not in juveniles. In juveniles and in *P. ulyssiponensis*, two sites with ambient pH differed as much as ambient and acidified sites, and functional enrichment never exceeded this baseline. Once the baseline was removed, a small set of functions recurred in both species.

### The pH signal in the P. caerulea methylome emerges with age

The contrast between life stages is the clearest result of this study. In *P. caerulea* adults, the two ambient sites differed at 4.4% of tested windows, comparisons with N2 at 7.7% and comparisons with N3 at 8.3–9.4%. N1 and N3 lie about 50 m apart on the same rocky shore of the Castello Aragonese and differ mainly in pH, yet they diverged nearly twice as much as the two ambient sites (8.3% versus 4.4%). Juveniles from the same sites, which had settled more recently, showed no gradient at all.

Two processes, which are not mutually exclusive, can explain why the signal appears with age. Methylation differences may accumulate during life under local conditions, as each individual responds to its environment over months or years. Alternatively, selection after settlement may favour particular methylation states. Larvae disperse in the plankton, so that juveniles at a site can originate from several source populations, whereas adults are the subset of settlers that survived local conditions. If survival at low pH depends on methylation states, or on genotypes that influence them, adult populations will become more distinct with age. Either way, the methylome of adult limpets records the time spent at low pH, and studies that sample a single life stage may reach different conclusions about whether vent populations differ epigenetically.

Adults and juveniles at Ischia were collected one year apart and sequenced in different runs, so the overall level of divergence should be compared between life stages with care. The gradient among adult comparisons, however, was found within a single set of samples sequenced together, with the lowest divergence between the two ambient sites, and is independent of these differences. Following cohorts through time or combining methylation profiling with transplants between ambient and acidified sites, as carried out previously at this vent (Calosi et al., 2013; Signorini et al., 2025a), would separate accumulation from selection.

In *P. caerulea*, most DMRs that distinguished N3 from both ambient sites were hypomethylated at N3, in adults (68 of 108) and, less markedly, in juveniles (194 of 335), whereas in *P. ulyssiponensis* they were mostly hypermethylated (455 of 647). Hypomethylation under elevated *p*CO_2_ was also reported in the pteropod *Limacina antarctica*, in which global methylation dropped by up to 56% within a day of exposure (Bogan et al., 2020), whereas corals showed both hyper- and hypomethylation (Putnam et al., 2016; Liew et al., 2018). Because lower gene body methylation is associated with more variable expression in invertebrates, reduced methylation has been proposed to increase the plasticity of gene expression in populations facing new environments (Venkataraman et al., 2024; Johnson & Wong, 2026). Hypomethylation at N3 may therefore allow more flexible expression of the affected genes in *P. caerulea* living at the lowest pH, although the opposite direction in *P. ulyssiponensis* indicates that this response is not shared between species.

### Site effects rival pH effects at volcanic vents

Sites with the same pH differed as much as sites with different pH in juveniles of *P. caerulea* and in *P. ulyssiponensis*. In juveniles, the two ambient sites differed at 5.9% of tested windows, within the range of the ambient–acidified comparisons (4.5–6.4%), and the ambient site N1 had the largest set of DMRs shared by all comparisons involving it (903, against 118–165 at the other sites), although it was represented by only four individuals. In *P. ulyssiponensis*, San Pietro was the most distinct site: it was involved in the two comparisons with the highest DMR proportions and determined the direction of methylation change in all comparisons in which it was included. San Pietro limpets also differ from those of N1 in size, biochemical biomarkers, respiration and ammonia excretion, differences attributed to hydrodynamics, nutrient availability and the proximity of a harbour and a sewage outfall (Signorini et al., 2025a, 2025b). The methylome reflects the same local differences. In *P. ulyssiponensis*, the absence of juveniles at San Pietro may have added to its distinctiveness.

Several processes can produce methylation divergence among sites with similar pH. Methylation can be induced by local conditions such as food, temperature regime or contaminants, as shown by oysters whose methylation and expression profiles depended on the field site to which they were outplanted (Dang et al., 2023). Methylation can also be partly heritable and genetically determined (Silliman et al., 2023; Venney et al., 2023). Broadcast spawners such as *Patella* are expected to show little neutral genetic structure over a few kilometres, although selection can generate genomic differentiation over tens of metres along natural CO_2_ gradients (Leiva et al., 2023; González-Delgado et al., 2024). Separating environmental from genetic sources of methylation divergence will require genotyping the same populations with dedicated genomic data, which would also show whether methylation differences between sites track genetic structure (Silliman et al., 2023).

These results change how epigenetic responses to ocean acidification should be studied at vents. Most vent studies compare resident populations with a single external control, often San Pietro in the case of Ischia (Calosi et al., 2013; Migliaccio et al., 2019; Munari et al., 2022; Signorini et al., 2023, 2025a, 2025b). In our data, such a contrast would have attributed site differences to pH in two of three datasets. Quantifying spatial variation in epigenetic baselines before interpreting differences as responses to stress is a recognised priority in marine environmental epigenetics (David et al., 2026). For vents, this means sampling at least two ambient sites per system, ideally inside and outside the vent area, and in more than one season.

### A shared functional core links methylation to vent phenotypes

Once categories shared with the ambient baseline were removed, eight Biological Process categories recurred in *P. caerulea* juveniles and *P. ulyssiponensis*: cell motility, anatomical structure development, cell differentiation, mitotic cell cycle, mRNA metabolic process, DNA-templated transcription, carbohydrate metabolic process, and protein catabolic process. Their recurrence across two species and several comparisons gives them more weight than any single enrichment test, and several match phenotypes of limpets at the same vent. *Patella caerulea* from N3 are larger and store more glycogen than those from ambient sites (Signorini et al., 2025a), consistent with differential methylation of genes involved in cell cycle, development and carbohydrate metabolism. In the coral *Stylophora pistillata*, long-term exposure to low pH similarly changed methylation of genes regulating cell cycle and body size, together with growth (Liew et al., 2018). Vent limpets also excrete less ammonia, suggesting reduced protein catabolism (Signorini et al., 2025b), and protein ubiquitination was the only Biological Process term to pass the false-discovery threshold. Protein ubiquitination is a recurrent target of methylation and expression changes in oysters exposed to elevated *p*CO_2_ (Venkataraman et al., 2024; Dang et al., 2023), and vesicle-mediated and transmembrane transport, also retained in several comparisons, are central to cellular responses to ocean acidification (Melzner et al., 2020).

The baseline also removed functions that would otherwise have been attributed to pH. Signalling was enriched in several acidified comparisons, but equally between ambient sites. Vent limpets upregulate carnitine and fatty acid metabolism (Signorini et al., 2025b), and a single-control design would have linked the methylation of lipid metabolism genes to low pH in juveniles, whereas after correction lipid metabolic process was retained only in *P. caerulea* adults at Sicily and in one *P. ulyssiponensis* comparison. In invertebrates, gene body methylation is associated mainly with expression stability, and changes in methylation of a gene often do not predict changes in its expression (Dixon & Matz, 2022; Venkataraman et al., 2024; Johnson & Wong, 2026). These categories therefore identify the gene sets whose methylation differs at low pH, and transcriptomes from the same tissue will show how their expression responds. Because we sampled the foot, links with biomineralisation, which takes place in the mantle, remain indirect.

### Replication across vents requires replicated controls

At San Giorgio, where the pH contrast is smaller (D’Alessandro et al., 2024), about 4% of tested windows were differentially methylated in both life stages of *P. caerulea*. Overlap between the two vent systems was small and not specific to acidification. In both life stages, the largest set of DMRs shared between Marina di Patti–San Giorgio and a single Ischia comparison involved the two ambient sites (140 DMRs with San Pietro–N1 in adults and 246 with Castello control–N1 in juveniles), whereas only 18 adult DMRs were shared exclusively with the two comparisons between N3 and the ambient sites. The data therefore do not yet show a methylation response shared between vent systems with different geochemistry. San Giorgio comparisons were corrected with the Ischia baseline, which assumes that site-level divergence is similar in the two systems. A second ambient site in Sicily would test the repeatability of the response directly, and the same design applied to other vent systems would show how general the signals identified here are.

## Conclusion

Volcanic CO_2_ vents are among the best natural models of future ocean acidification, and our replicated design across two vents, two species and two life stages shows how their epigenetic signal should be read. A pH-associated component of the methylome exists in *P. caerulea*, but it is detectable only in adults, which have spent their lives at low pH, and most DMRs that distinguish the most acidified site from the ambient sites are hypomethylated. Elsewhere, methylation divergence between ambient sites matched that between ambient and acidified sites, so that a single control would have attributed local differences to acidification. Using the comparison between two ambient sites as a baseline removed about half of the candidate functions that would otherwise have been interpreted as responses to low pH, and this addition to the sampling design is what makes epigenetic signals at vents interpretable. A small set of functions linked to development, cell cycle, transcription and metabolism recurred across species once the baseline was accounted for. Epigenetic responses to ocean acidification in the field therefore need to be read against two references: the age of the organisms sampled and the methylation variation among ambient sites.

## Acknowledgements

We thank Antonio Miccio and Caterina Iacono of the Marine Protected Area “Regno di Nettuno” (Ischia) for granting sampling permits and Ilaria d’Aniello for her support during fieldwork. Sequencing was performed at the Functional Genomics Center Zurich (FGCZ), and data were produced and analysed in collaboration with the Genetic Diversity Centre (GDC), ETH Zürich. We thank Niklaus Zemp (GDC) for bioinformatic support. Computational work was carried out on the Euler cluster of ETH Zürich.

## Author Contributions

**SGS:** Investigation, Formal analysis, Data curation, Visualization, Writing – original draft, Writing – review & editing, Project administration. **JLS:** Methodology, Formal analysis, Visualization, Writing – original draft, Writing – review & editing. **MRG:** Investigation, Writing – review & editing. **MM:** Investigation, Writing – review & editing. **FC:** Investigation, Writing – review & editing. **MDA:** Investigation, Writing – review & editing. **MCG:** Investigation, Writing – review & editing. **CDT:** Conceptualization, Funding acquisition, Writing – review & editing. **AATW:** Conceptualization, Methodology, Resources, Funding acquisition, Supervision, Project administration, Writing – original draft, Writing – review & editing.

## Data Accessibility and Benefit-Sharing

Raw sequencing reads have been deposited in the European Nucleotide Archive (ENA) under BioProject PRJEB131615. Samples at Ischia were collected with the permission of the Marine Protected Area “Regno di Nettuno”. Benefits from this research accrue from the public sharing of data and results and from the collaboration with Italian research institutions, as described above.

## Supporting Information

Additional supporting information (Figures S1–S10 and Tables S1–S5) is provided in a separate file.

