## Supplementary figures for "Life stage and local site shape the epigenetic signature of ocean acidification in vent limpets"


### Supplementary table captions:

**Table S1.** Sampling details (species, sample name, site, coordinates, pH, life stage and sampling date) of all *P. caerulea* and *P. ulyssiponensis* individuals, with the reason for exclusion where applicable.

**Table S2.** DNA extraction (tissue, elution volume, Qubit and NanoDrop measurements, shearing time) and library preparation data (concentration, mean library size and molarity) for all *P. caerulea* and *P. ulyssiponensis* samples.

**Table S3.** Quality-control statistics of each *P. caerulea* and *P. ulyssiponensis* library obtained with BISCUIT v1.6.1 and SAMtools v1.22.1.

**Table S4.** Summary of the 20 pairwise comparisons. Tested windows, 1-kb windows tested for differential methylation; DMRs, significant differentially methylated regions ($q \leq 0.01$, mean methylation difference > 10%), with the numbers hypermethylated and hypomethylated at the second site relative to the first; % DMRs, DMRs as a percentage of tested windows. Gene universe columns give the tested windows and DMRs overlapping at least one gene; annotated columns, those overlapping at least one gene with a GO term, which are the only ones used in the enrichment analysis, with their percentages of DMRs and of tested windows. Genes in topGO universe, GO-annotated genes overlapping tested windows, used as the background for enrichment. Windows on the mitochondrial genome were removed before all counts; their number is given in the last column, and no DMR overlapped with the mitogenome.

**Table S5.** GO terms significantly enriched after correction for multiple testing (Benjamini–Hochberg FDR < 0.05). For each species, life stage, vent system, comparison it is shown the gene ontology (BP, MF or CC), GO identifier and term name, gene ration ratio as the number of annotated genes overlapping DMRs in relation to the total number of annotated genes in the comparison's gene universe, topGO weight01 Fisher $p$-value, FDR-adjusted $p$-value and size of the gene universe. Enrichment was tested on all genes overlapping DMRs, regardless of the direction of methylation change.

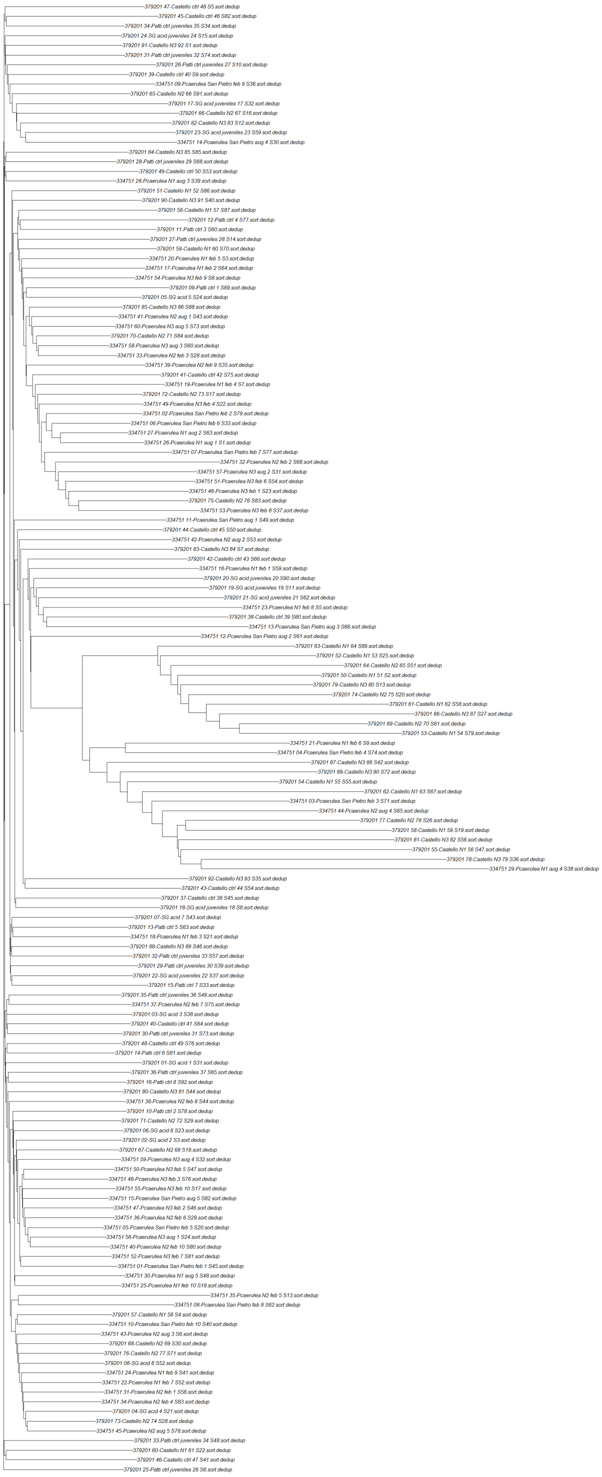


**Figure S1.** Neighbour-joining tree based on mitochondrial variants of *Patella caerulea* from the Ischia and Sicily vent systems. Individuals forming the separate clade were identified as not belonging to *P. caerulea* and were removed from all analyses.

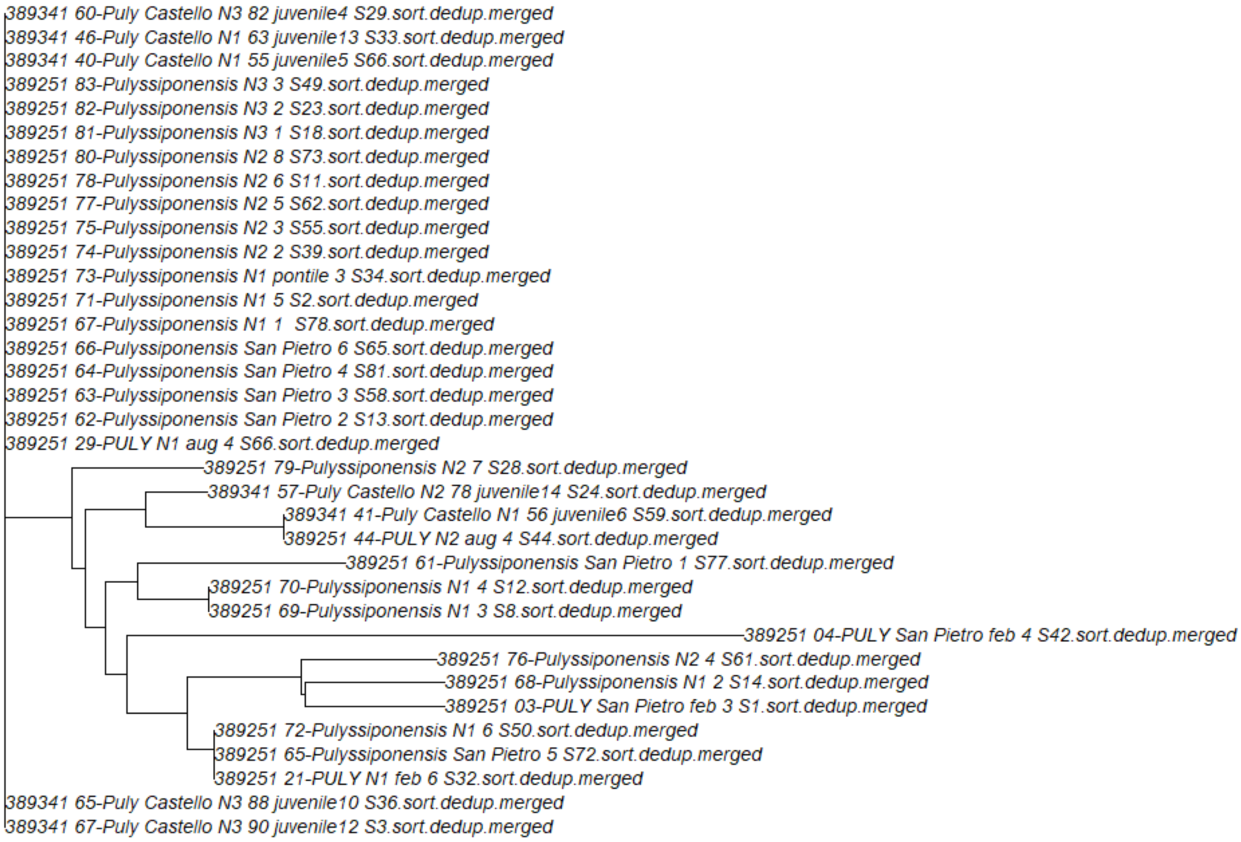


**Figure S2.** Neighbour-joining tree based on mitochondrial variants of *Patella ulyssiponensis* from the Ischia vent system.

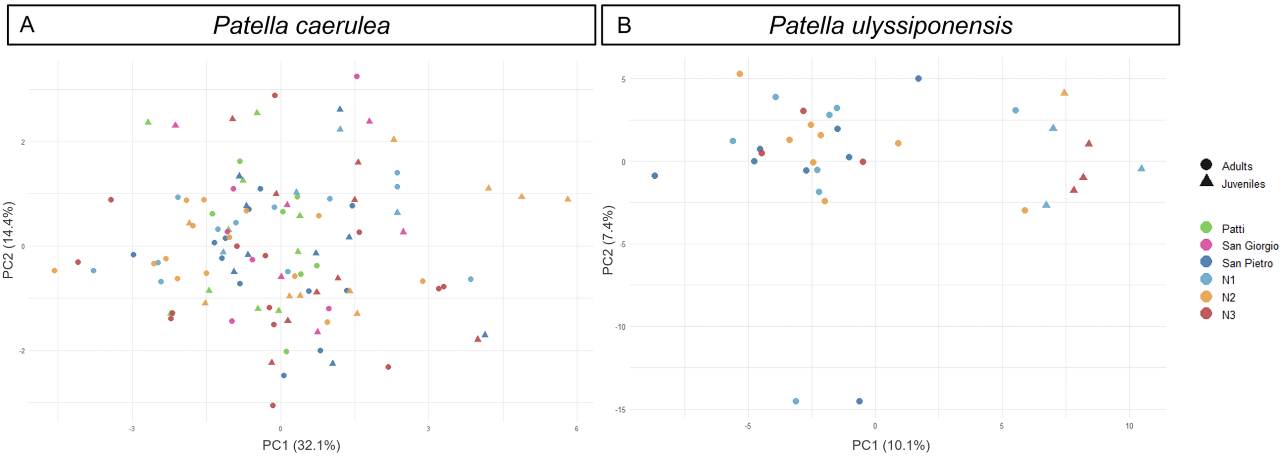


**Figure S3.** Principal component analysis of CpG methylation in (A) *P. caerulea* and (B) *P. ulyssiponensis*. Circles, adults; triangles, juveniles; colours indicate sampling sites.

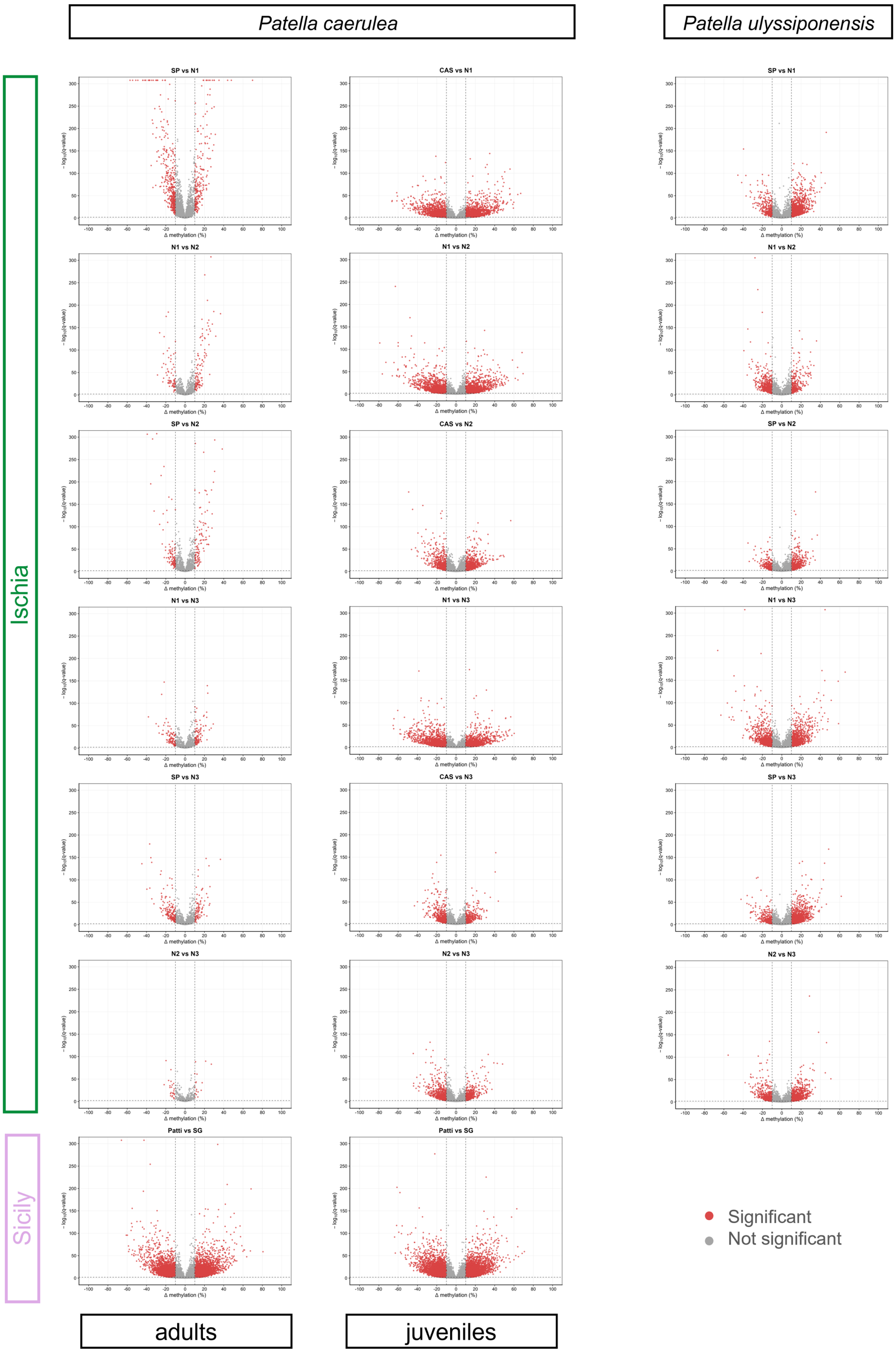



**Figure S4.** Volcano plots of 1-kb windows for each pairwise comparison in *P. caerulea* adults and juveniles and in *P. ulyssiponensis*. Red points indicate differentially methylated regions ($q \leq 0.01$, methylation difference > 10%); dashed lines mark the ±10% threshold. SP, San Pietro; CAS, Castello_ctrl; SG, San Giorgio.

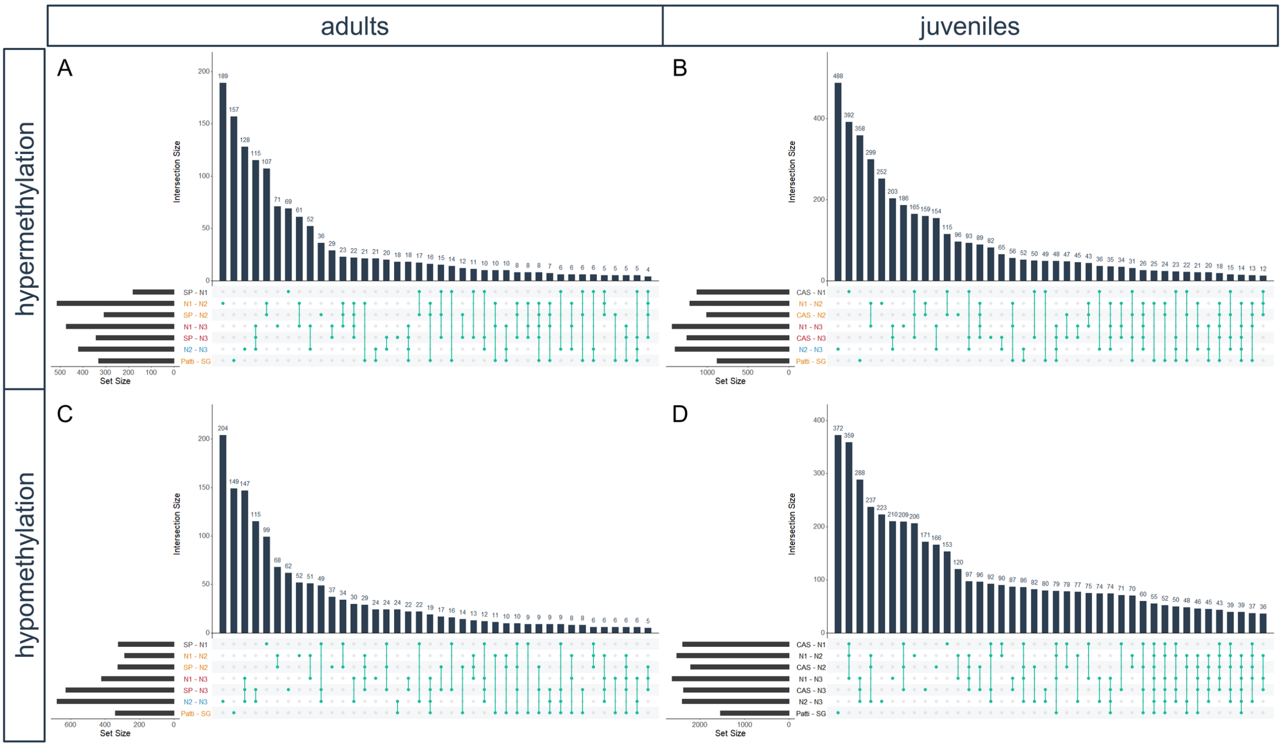


**Figure S5.** Overlap of hypermethylated (A, B) and hypomethylated (C, D) differentially methylated regions among pairwise comparisons in *P. caerulea* adults (A, C) and juveniles (B, D). Horizontal bars show the number of DMRs per comparison; vertical bars show the number of DMRs shared by the combination of comparisons indicated by connected dots.

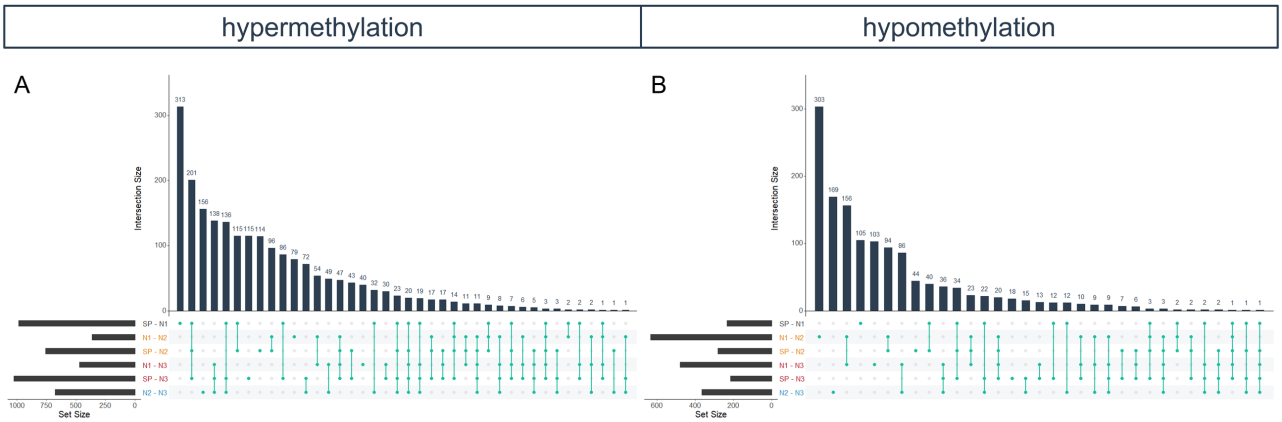


**Figure S6.** Overlap of hypermethylated (A) and hypomethylated (B) differentially methylated regions among pairwise comparisons in *P. ulyssiponensis*. Horizontal bars show the number of DMRs per comparison; vertical bars show the number of DMRs shared by the combination of comparisons indicated by connected dots.

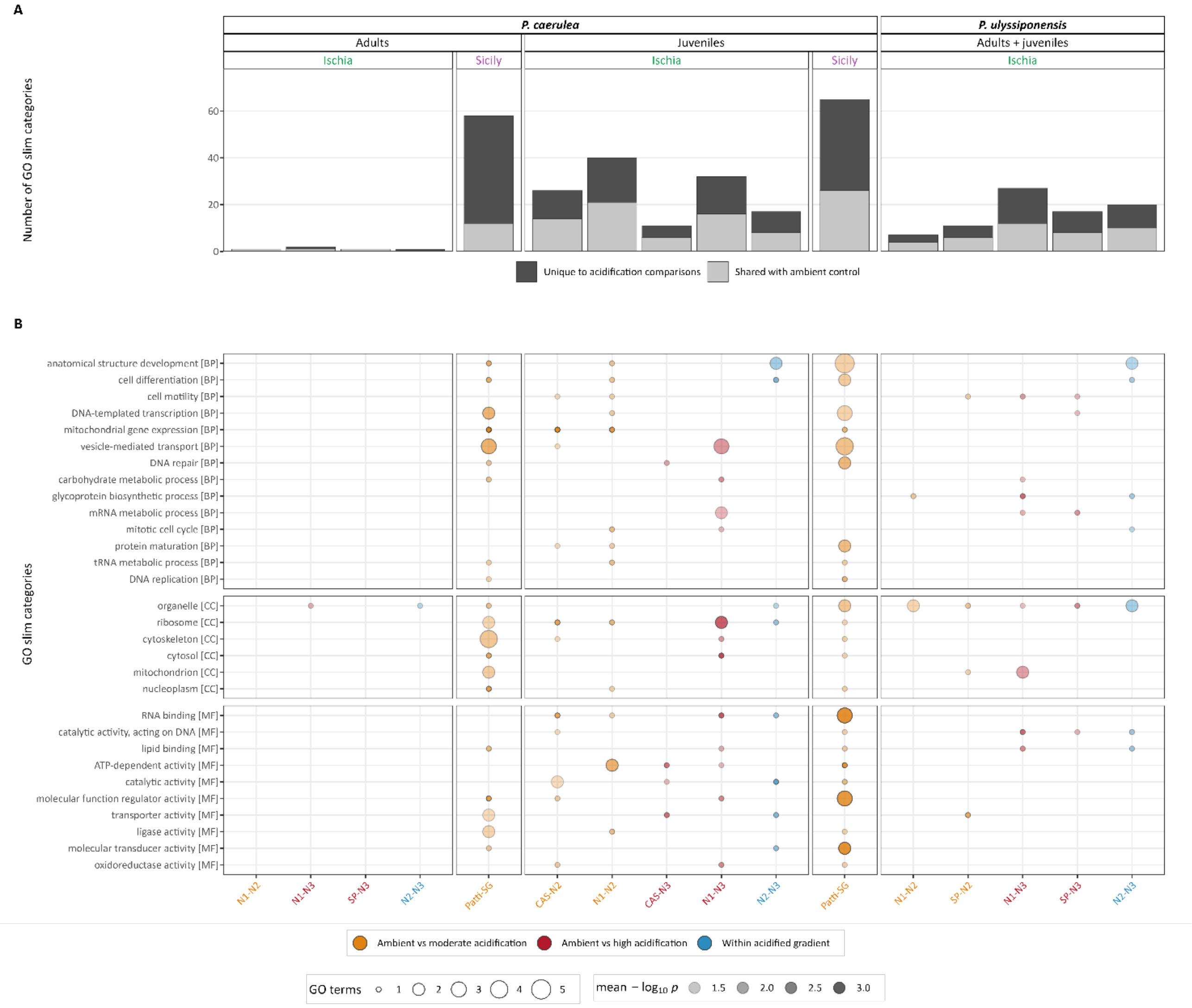



**Figure S7.** GO-slim categories enriched after correction against the ambient baseline, in each acidified comparison. (A) Number of GO-slim categories enriched in each comparison, (unadjusted Fisher $p < 0.05$), divided into categories also enriched in the ambient-versus-ambient comparison of the same dataset (light grey) and categories unique to the acidification comparison (dark grey). (B) GO-slim categories retained after baseline correction. Circle colour indicates the acidification class of the comparison; circle size, the number of contributing GO terms, and colour saturation, the mean $-\log_{10}$ unadjusted Fisher $p$ of those terms. The 30 categories supported by the most comparisons are shown, grouped by ontology (BP, biological process; CC, cellular component; MF, molecular function).

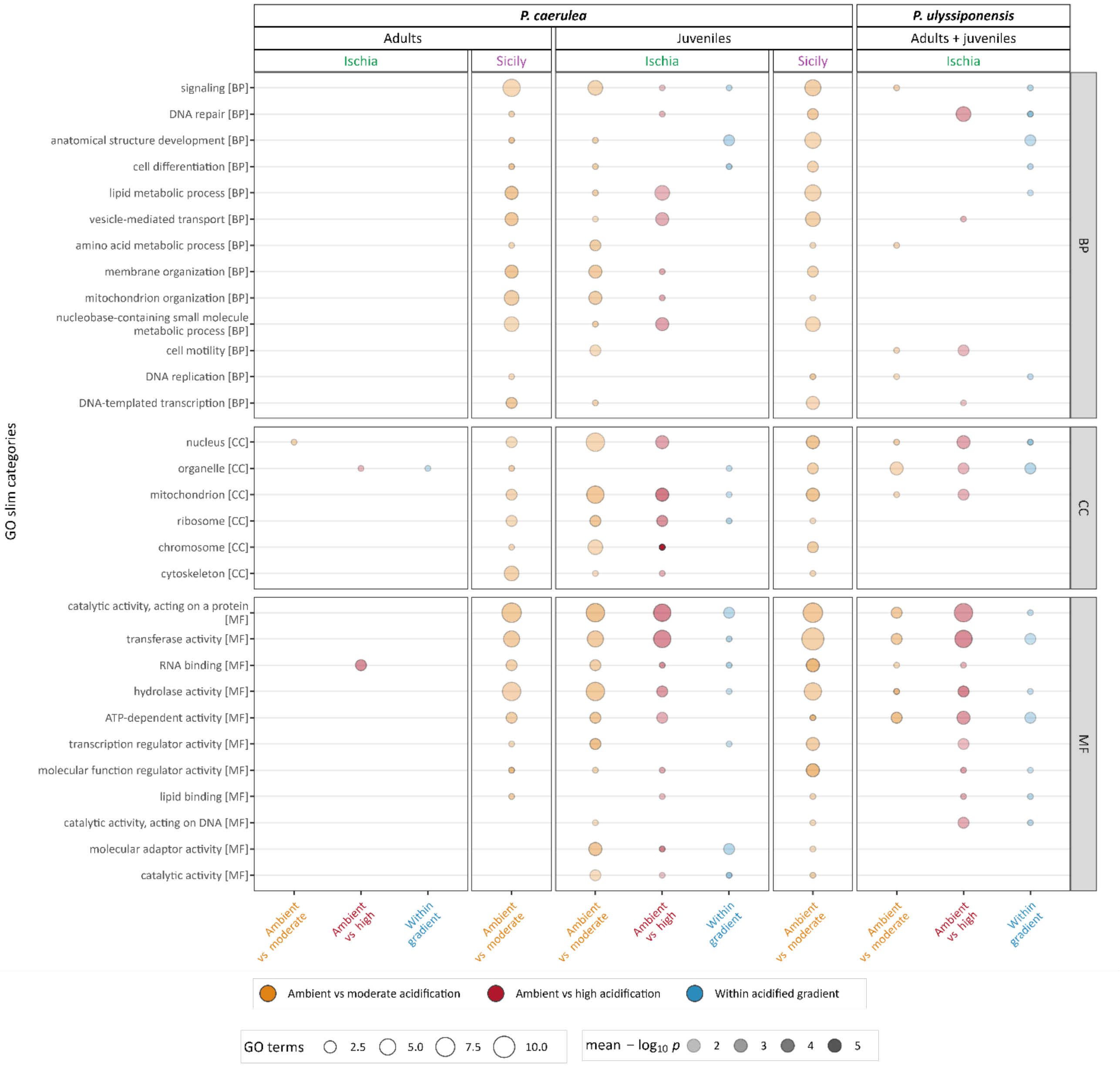


**Figure S8.** GO-slim categories enriched in each acidification class without correction against the ambient baseline (linked to Figure 4B). Categories enriched at unadjusted Fisher $p < 0.05$ are shown before removal of those also enriched in the ambient-versus-ambient comparison. Circle colour indicates the acidification class; circle size, the number of supporting GO terms, summed across the comparisons in the class; and colour saturation, the mean $-\log_{10}$ unadjusted Fisher $p$ of those terms, averaged across all supporting terms and weighted by term count. The 30 categories supported by the most comparisons are shown.

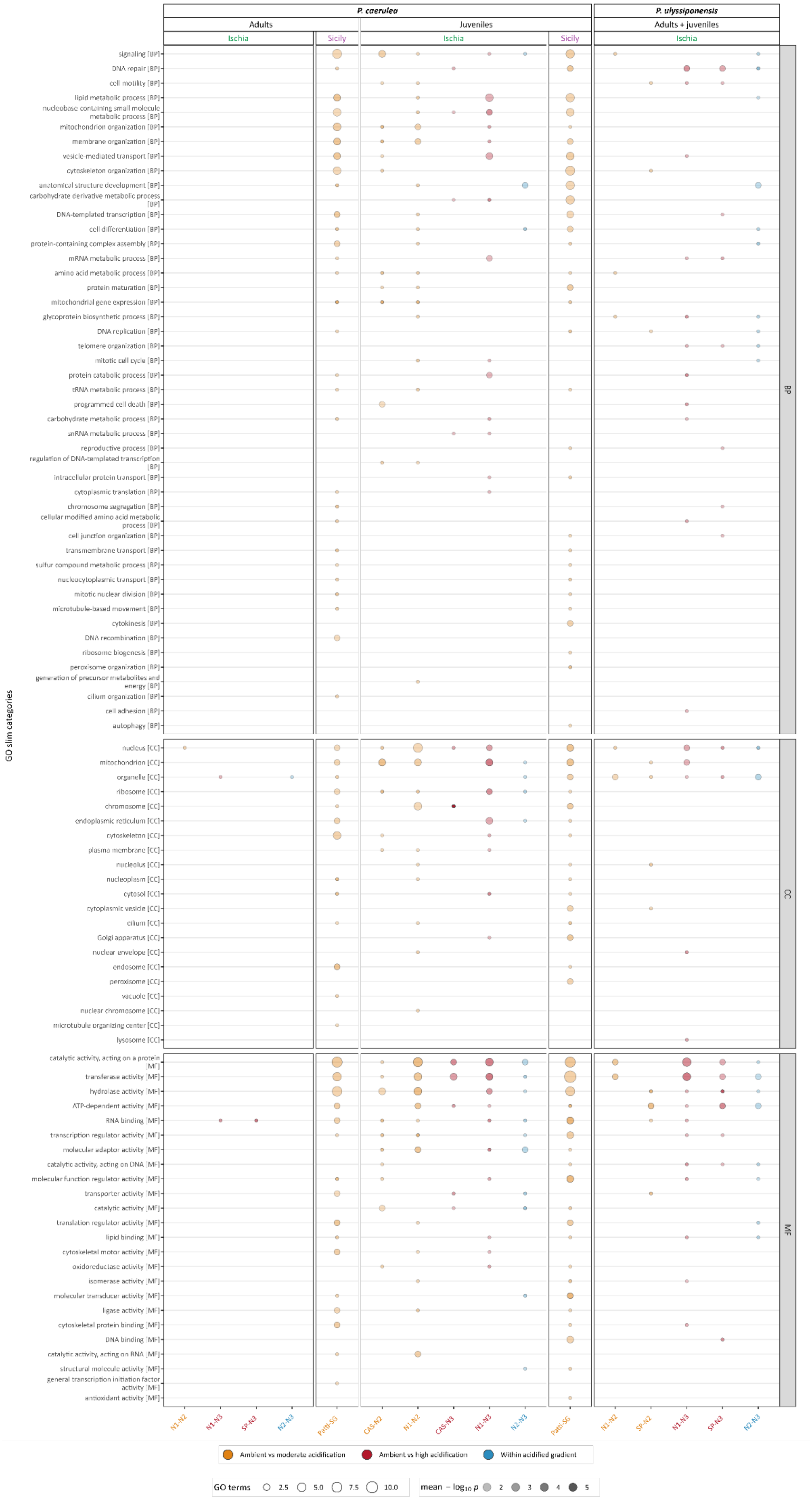

P. caerulea
P. ulyssiponensis
Adults
Juveniles
Adults + juveniles
Ischia
Sicily
Ischia
Sicily
Ischia
GO slim categories
BP
signaling [BP]
DNA repair [BP]
cell motility [BP]
lipid metabolic process [BP]
nucleobase-containing small molecule metabolic process [BP]
mitochondrion organization [BP]
membrane organization [BP]
vesicle-mediated transport [BP]
cytoskeleton organization [BP]
anatomical structure development [BP]
carbohydrate derivative metabolic process [BP]
DNA-templated transcription [BP]
cell differentiation [BP]
protein-containing complex assembly [BP]
mRNA metabolic process [BP]
amino acid metabolic process [BP]
protein maturation [BP]
mitochondrial gene expression [BP]
glycoprotein biosynthetic process [BP]
DNA replication [BP]
telomere organization [BP]
mitotic cell cycle [BP]
protein catabolic process [BP]
tRNA metabolic process [BP]
programmed cell death [BP]
carbohydrate metabolic process [BP]
snRNA metabolic process [BP]
reproductive process [BP]
regulation of DNA-templated transcription [BP]
intracellular protein transport [BP]
cytoplasmic translation [BP]
chromosome segregation [BP]
cellular modified amino acid metabolic process [BP]
cell junction organization [BP]
transmembrane transport [BP]
sulfur compound metabolic process [BP]
nucleocytoplasmic transport [BP]
mitotic nuclear division [BP]
microtubule-based movement [BP]
cytokinesis [BP]
DNA recombination [BP]
ribosome biogenesis [BP]
peroxisome organization [BP]
generation of precursor metabolites and energy [BP]
cilium organization [BP]
cell adhesion [BP]
autophagy [BP]
CC
nucleus [CC]
mitochondrion [CC]
organelle [CC]
ribosome [CC]
chromosome [CC]
endoplasmic reticulum [CC]
cytoskeleton [CC]
plasma membrane [CC]
nucleolus [CC]
nucleoplasm [CC]
cytosol [CC]
cytoplasmic vesicle [CC]
cilium [CC]
Golgi apparatus [CC]
nuclear envelope [CC]
endosome [CC]
peroxisome [CC]
vacuole [CC]
nuclear chromosome [CC]
microtubule organizing center [CC]
lysosome [CC]
MF
catalytic activity, acting on a protein [MF]
transferase activity [MF]
hydrolase activity [MF]
ATP-dependent activity [MF]
RNA binding [MF]
transcription regulator activity [MF]
molecular adaptor activity [MF]
catalytic activity, acting on DNA [MF]
molecular function regulator activity [MF]
transporter activity [MF]
catalytic activity [MF]
translation regulator activity [MF]
lipid binding [MF]
cytoskeletal motor activity [MF]
oxidoreductase activity [MF]
isomerase activity [MF]
molecular transducer activity [MF]
ligase activity [MF]
cytoskeletal protein binding [MF]
DNA binding [MF]
catalytic activity, acting on RNA [MF]
structural molecule activity [MF]
general transcription initiation factor activity [MF]
antioxidant activity [MF]
N1-N2
N1-N3
SP-N3
N2-N3
Patti-SG
CAS-N2
N1-N2
CAS-N3
N1-N3
N2-N3
Patti-SG
N1-N2
SP-N2
N1-N3
SP-N3
N2-N3
Ambient vs moderate acidification
Ambient vs high acidification
Within acidified gradient
GO terms 2.5 5.0 7.5 10.0
mean $-\log_{10} p$ 2 3 4 5

**Figure S9.** GO-slim categories enriched in each pairwise acidified comparison without correction against the ambient baseline correction. All categories enriched at unadjusted Fisher $p < 0.05$ in the acidified comparisons are shown. Circle colour indicates the acidification class of the comparison; circle size, the number of supporting GO terms; and colour saturation, the mean $-\log_{10}$ unadjusted Fisher $p$ of those terms.

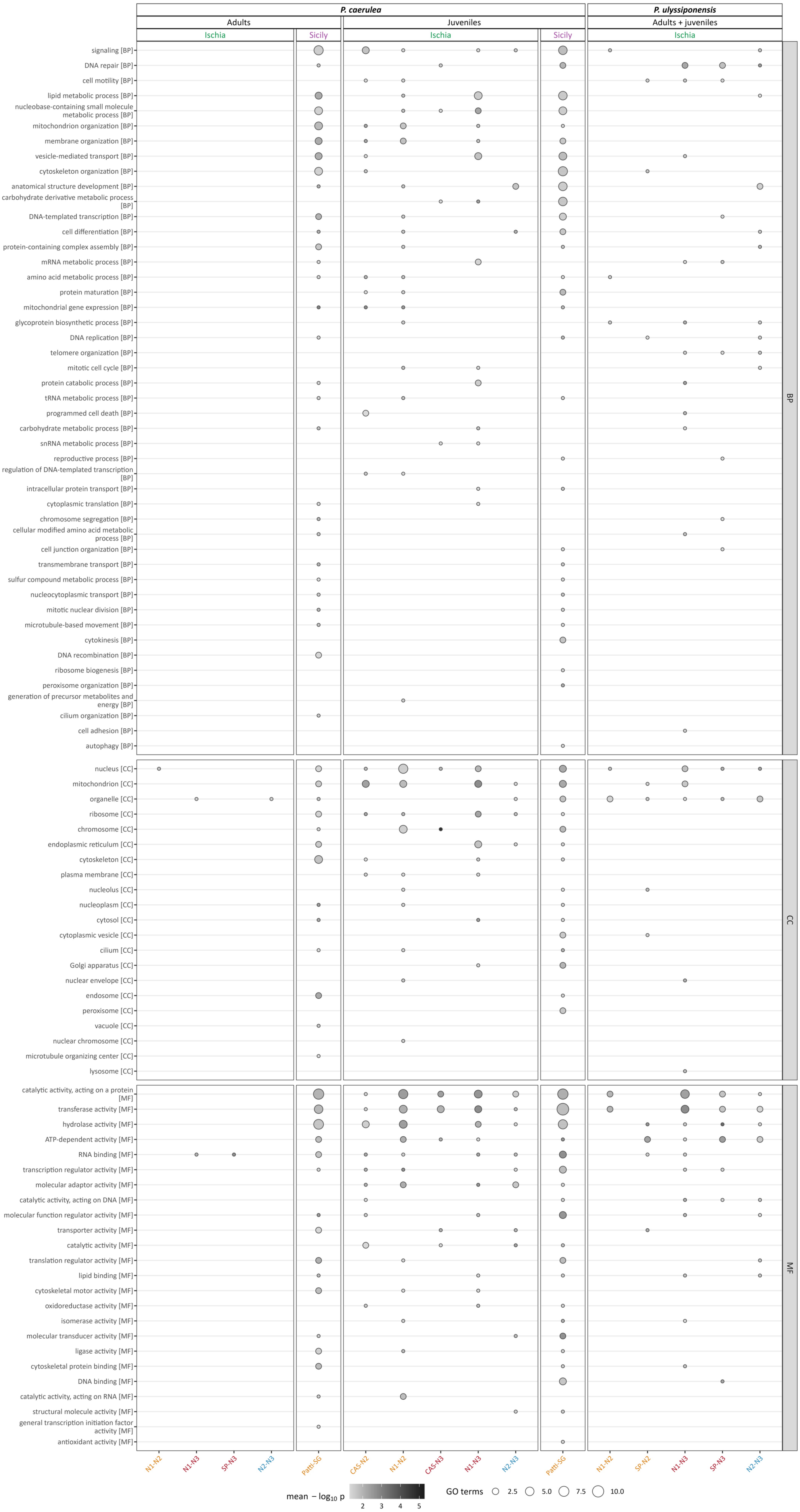

P. caerulea
P. ulyssiponensis
Adults
Juveniles
Adults + juveniles
Ischia
Sicily
Ischia
Sicily
Ischia
signaling [BP]
DNA repair [BP]
cell motility [BP]
lipid metabolic process [BP]
nucleobase-containing small molecule metabolic process [BP]
mitochondrion organization [BP]
membrane organization [BP]
vesicle-mediated transport [BP]
cytoskeleton organization [BP]
anatomical structure development [BP]
carbohydrate derivative metabolic process [BP]
DNA-templated transcription [BP]
cell differentiation [BP]
protein-containing complex assembly [BP]
mRNA metabolic process [BP]
amino acid metabolic process [BP]
protein maturation [BP]
mitochondrial gene expression [BP]
glycoprotein biosynthetic process [BP]
DNA replication [BP]
telomere organization [BP]
mitotic cell cycle [BP]
protein catabolic process [BP]
tRNA metabolic process [BP]
programmed cell death [BP]
carbohydrate metabolic process [BP]
snRNA metabolic process [BP]
reproductive process [BP]
regulation of DNA-templated transcription [BP]
intracellular protein transport [BP]
cytoplasmic translation [BP]
chromosome segregation [BP]
cellular modified amino acid metabolic process [BP]
cell junction organization [BP]
transmembrane transport [BP]
sulfur compound metabolic process [BP]
nucleocytoplasmic transport [BP]
mitotic nuclear division [BP]
microtubule-based movement [BP]
cytokinesis [BP]
DNA recombination [BP]
ribosome biogenesis [BP]
peroxisome organization [BP]
generation of precursor metabolites and energy [BP]
cilium organization [BP]
cell adhesion [BP]
autophagy [BP]
BP
nucleus [CC]
mitochondrion [CC]
organelle [CC]
ribosome [CC]
chromosome [CC]
endoplasmic reticulum [CC]
cytoskeleton [CC]
plasma membrane [CC]
nucleolus [CC]
nucleoplasm [CC]
cytosol [CC]
cytoplasmic vesicle [CC]
cilium [CC]
Golgi apparatus [CC]
nuclear envelope [CC]
endosome [CC]
peroxisome [CC]
vacuole [CC]
nuclear chromosome [CC]
microtubule organizing center [CC]
lysosome [CC]
CC
catalytic activity, acting on a protein [MF]
transferase activity [MF]
hydrolase activity [MF]
ATP-dependent activity [MF]
RNA binding [MF]
transcription regulator activity [MF]
molecular adaptor activity [MF]
catalytic activity, acting on DNA [MF]
molecular function regulator activity [MF]
transporter activity [MF]
catalytic activity [MF]
translation regulator activity [MF]
lipid binding [MF]
cytoskeletal motor activity [MF]
oxidoreductase activity [MF]
isomerase activity [MF]
molecular transducer activity [MF]
ligase activity [MF]
cytoskeletal protein binding [MF]
DNA binding [MF]
catalytic activity, acting on RNA [MF]
structural molecule activity [MF]
general transcription initiation factor activity [MF]
antioxidant activity [MF]
MF
N1-N2
N1-N3
SP-N3
N2-N3
Patti-SG
CAS-N2
N1-N2
CAS-N3
N1-N3
N2-N3
Patti-SG
N1-N2
SP-N2
N1-N3
SP-N3
N2-N3
mean $-\log_{10}$ p
2
3
4
5
GO terms
2.5
5.0
7.5
10.0

**Fig. S10** GO-slim categories enriched in each acidified comparison before baseline correction, for Biological Process (BP), Cellular Component (CC) and Molecular Function (MF). Point size indicates the number of contributing GO terms; shading indicates the mean $-\log_{10} p$.
